# Creating Galathea: A Coastal Community Marine Survey Tool

**DOI:** 10.64898/2026.12.18.775173

**Authors:** Richard M. Wilkie, Jonathan Dent, Vicki Last

## Abstract

Existing marine survey methods do not empower community groups to (1) share recent activity with stakeholders, or (2) plan future surveys. To this end the authors created ‘Galathea’, a cloud-first application for logging the substrata and species evident within large volumes of photographs (and/or videos) time-linked with geospatial data. More than 50 surveys have been logged for 5 Scottish coastal community groups using snorkel, SCUBA, and baited camera methods, including 9 new records of spurdog sharks (*Squalus acanthias*). Previously unrecorded eelgrass (*Zostera marina*), maerl and native oysters (*Ostrea edulis*) priority marine features have also been mapped. We are currently investigating how Galathea can output data to be included in databases such as the geodatabase of marine features adjacent to Scotland (GeMS). The long-term goal is to increase visibility and validity of UK community collected marine data, enabling communities to make a meaningful contribution to decisions affecting the coastal environment.

## INTRODUCTION

We are volunteers for a local charity for the Marine and Coastal Conservation of Loch Linnhe (MaCCOLL SC053088)^1,2^ based in Duror and Kentallen, bordering the Lynn of Lorn National Scenic Area in Argyll on the west coast of Scotland (Figure 1) and part of the Scottish Coastal Community Network^3^. Residents believe this to be a very special and beautiful place - within 5 km our landscape moves from peaks 1 km high (such as Beinn a’Bheithir) down through ancient temperate rainforest via two Atlantic salmon (*Salmo salar*) rivers to connect with the sea at Loch Linnhe. Whilst the region is part of the Argyll Coast and Islands Hope Spot^4^ and the Firth of Lorn ISRA^5^ (Important Shark and Ray Area), it falls outside of the nearby Loch Sunart to the Sound of Jura Marine Protected Area (MPA). Despite decades of surveys of the west coast of Scotland there remain many areas where there is little or no data. The nature of convoluted sea-lochs means that Argyll alone has a coastline approximately 4,800 km in length, making gathering a comprehensive dataset challenging. Coastal Community Groups (CCGs) can make a significant contribution to this evidence-base, bringing a wealth of lived experience and knowledge of their local environment to help identify potential regions of interest, whilst also being well placed to carry out repeated monitoring surveys of local regions, to identify changes, particularly after major events (e.g. pollution or weather incidents). Community groups have a vested interest in the long-term health of their local environment and are motivated to monitor sites when there are new industrial developments or changes to government policies.

**Figure 1.**
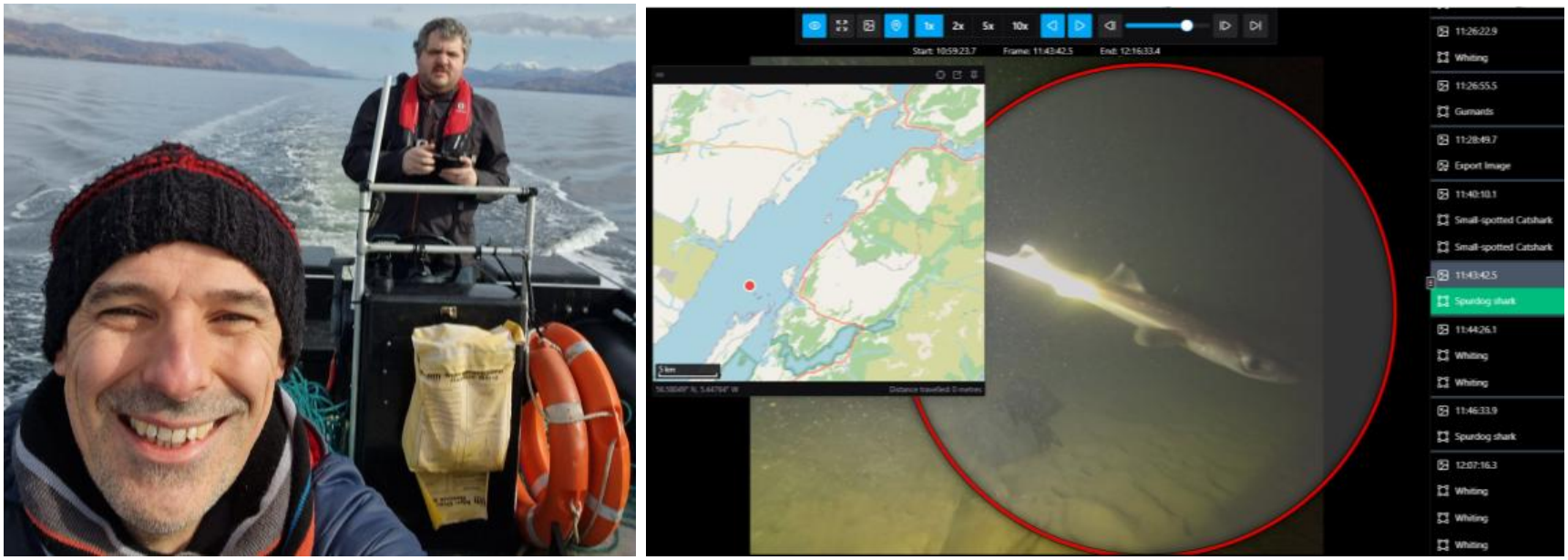
Left Panel: Two of the authors carrying out a Baited Remote Underwater Video (BRUV) survey in Loch Linnhe on 2nd April 2026. Right Panel: The survey loaded in Galathea, showing a frame coded with a spurdog shark and in the inset map displaying the location of that BRUV drop (bottom left red dot).

The general threats and pressures on marine environments have been well described elsewhere (e.g. Preston et al.^6^), however it is worth highlighting three large-scale pressures that are of particular relevance in Loch Linnhe: 1) The Glensanda superquarry (the largest granite quarry in Europe) is located ∼15km from Duror and annually ships 6-8 million tons of aggregates exclusively by sea, 2) Eleven finfish aquaculture (fish farm) sites in Loch Linnhe within 20km of Duror, 3) Unrestricted demersal mobile commercial fishing (dredges, trawls etc.), creel fishing and recreational fishing in the MaCCOLL region. The potential impacts of these industries span from changes in water quality (e.g. increased sediment or other pollution) that could impact vulnerable species such as native oysters (*Ostrea edulis*) and eelgrass (*Zostera spp*.), through to increases in disease and damage to vulnerable populations (e.g. genetic introgression in wild Atlantic salmon populations from escaped farmed salmon^7^).

We have learned that any attempt to protect the marine environment begins with having accurate data on what is contained in a region. In 2023 a small group of volunteers from our villages received Seasearch^8^ training to learn how to accurately log habitats and species observed when snorkeling or SCUBA diving. Our goal was to begin to fill-in-the-blanks for our local coastline, especially to help identify the presence of unrecorded Priority Marine Features (PMFs) that are vulnerable or endangered. PMFs are specific marine species or habitats identified by nature conservation bodies as being of national importance for conservation, protection, and management. Some high-profile habits/species such as ‘seagrass’ (a catch-all term that includes subtidal and intertidal eelgrass: *Zostera marina and Zostera noltii*) are well supported by groups such as the Scottish Seagrass Collaborative^9^ and organizations such as Project Seagrass^10^ who have developed their own support software (Seagrass Spotter^11^) which enables individuals and community groups to quickly and easily log new sites, and provide photographic evidence. There are, however, many other PMFs (e.g. beds of maerl, horse mussels, or flame shells) that do not have specialist conservation groups where Seasearch records have traditionally been one of the best ways for a CCGs to ensure that data finds its way into Marine Recorder Online^12^ which can then feed into databases such as GeMS^13^ that are used for future planning purposes. The Scottish government recently (14 September 2026) launched a public consultation over 76 MPAs and 90 Priority Marine Feature (PMF) management areas for 11 PMFs that are most vulnerable to demersal mobile fishing gear. Many recent sites have been identified from Seasearch records of habitats, but unfortunately the consultation does not contain the MaCCOLL region.

The training provided by organisations such as NatureScot^14^ or Seasearch Scotland can be hugely beneficial for volunteers and their community groups, enabling the collection of good quality data about their regions. Once trained the volunteers themselves become a huge asset, collecting data at a scale that would otherwise be difficult (and prohibitively expensive) to gather (e.g. there were 191,688 Seasearch records in Scotland between 1977 and 2021^15^). Most current systems for logging data have been designed by scientists with the priority being data quality, validation, standardisation and long-term stewardship. Whilst this approach closely aligns with needs of the government (e.g. accurate data used for long-term planning purposes), the systems do not necessarily meet the needs of the community groups who are providing the data. CCGs require tools that quickly and easily enable them to organise their data, assess current activities and interpret and communicate findings. In particular there are two key functions that diverge from the needs of scientists/government:

### (1) Communication with stakeholders

Any community group is only as strong as its membership and reporting on recent activity is a critical part of ensuring a vibrant and growing group. Sharing images or videos of surveys can powerfully highlight what life is hidden under the water, and be used to help explain why a region needs to be protected. It has never been easier to reach a wide audience via social media, however, extracting key information from completed forms and surveys, finding engaging images or videos, creating new reports with lay-person descriptions of findings and circulating to relevant groups all takes time. Similarly communicating about and coordinating activities with other community groups requires additional support to ensure relevant information is shared in a timely fashion. CCGs often receive funds to carry out these components of their work (or to fund equipment used in their activities). Evidence that the funded work has been completed alongside metrics to evidence claims that a project has been successful are crucial to attract further funding. All this communication would ideally be supported by the same software system that is used to record surveys rather than being additional tasks for the community group.

### (2) Future planning

As a community group carries out more surveys there becomes a pressing need to maintain a log of activities (when, where and what type of surveys have already been conducted) to avoid accidentally revisiting the same sites and to plan future activities based on an analysis of what was found in previous surveys. There is also a further communication requirement here, sharing survey information with other CCGs to support collaboration and aid the development of increasingly informed monitoring programmes (as well as avoiding duplication of surveying effort).

To address these issues the first authors (both MaCOLL volunteers, one a professional software engineer (JD) and the other a Seasearch Surveyor, ScotSAC SCUBA diver and BSAC Snorkel Guide (RMW)) started to design and build a piece of software (‘Galathea’) to support CCGs collecting and analysing their data. Most CCGs have very limited resources, with volunteers working around many other competing demands (e.g. day jobs) so it is essential that this system is quick and easy-to-use and free at the point of use. Whilst the software remains under development, with some ambitious long-term goals, the current version already has considerable utility for CCGs. This manuscript describes the initial development process and reflects on the current usage of Galathea and its utility managing marine biodiversity data.

## DESIGN

Over the last decade there have been a number of technological advances which means that digital video cameras are now ubiquitous, and GPS units and mapping have become mainstream. Whilst it has never been easier to gather evidence for the presence of different habitats and species, once a CCG starts collecting data it quickly becomes evident that organising data in a way that is easily shared and interrogated can be a huge challenge. A year spent collecting data for a CCG led to the identification of a number of problems that could be readily solved using software (Table 1). High-resolution video quickly exceeds cheap/free cloud storage solutions and use of external hard-drives is limiting since only one individual in the group has access to the underlying data. CCG members are often separated by long travel times (e.g. on different islands) which adds to the challenge of using physical media. Drive failure is catastrophic so data-backups are needed and managing backup processes successfully in a group of volunteers (sometimes with little technical expertise) living in rural areas (often with slow internet connections) is not trivial. There also remains the considerable challenge of how to interrogate stored files should a need arise, i.e. trying to find a single frame in a particular video that shows a specific species or habitat. Whilst there are various existing software solutions for analysing camera-trap footage (e.g. Wildlife Insights^16^ or TrapTagger^17^) in October 2023 we could find nothing that was suitable for managing the marine footage captured by initial MaCCOLL surveys. A single frame of marine footage can contain a dozen individuals of the same species, and dozens of different species across a wide range of possible habitats. Useful analysis should enable the user to quickly capture a diverse set of properties. Furthermore, unlike terrestrial surveys, in most marine surveys (with the exception being BRUV methods) the camera is mobile (e.g. recording video whilst snorkeling or diving, or drifting in a boat with a drop-down camera system) and as the camera moves the new habitats and species that are revealed need to be coded and ideally linked to the geospatial location at that time.

**Table 1.** Summary of the main design components identified for building Galathea.

| **Problem/Requirement:** | **Design:** | **Benefits:** |
|---|---|---|
| No dedicated analysis PC | Web-based application | No local installation or updates required |
| Managing large volumes of survey imagery (photographs and/or videos) | Centralised storage of annotated images | Evidence that is organised and readily accessible |
| Secure, accessible, scalable data storage | Cloud-based access | No data loss<br>Ready user access from any geographic location<br>No restrictions on quantity of data stored |
| Many survey methods containing mobile species or static habitats | Flexible annotation of photographic of video images | The ability to identify all types of Priority Marine Features using different survey types |
| Storing evidence for site locations | Time-stamp used to link photo frames with GPS | No need to use complex GIS software to link survey tracks to species/habitats |
| Finding relevant evidence amongst collected data | Filtered reporting | Easy reporting of CCG activity |

**Table 2.** Total surveys logged in Galathea by November 2026. Rows separate totals by survey type and columns separate surveys by community group.

|  | **All** | MaCCOLL | COAST | Ss.Uig<sup>a</sup> | AWL<sup>b</sup> | LLS<sup>c</sup> |
|---|---|---|---|---|---|---|
| **All** | **52** | **42** | **5** | **2** | **2** | **1** |
| BRUV | **30** | 30 | 0 | 0 | 0 | 0 |
| SCUBA | **11** | 2 | 5 | 2 | 2 | 0 |
| Snorkel | **9** | 8 | 0 | 0 | 0 | 1 |
| Surface | **2** | 2 | 0 | 0 | 0 | 0 |

<sup>a</sup>Ss.UIg = Seasearch Uig, <sup>b</sup>AWL = Action West Loch, <sup>c</sup>LLS = Loch Leven Seasavers

The development of digital mapping software has made it much easier for non-experts to visualise geospatial data. Digital maps have revolutionised the accessibility of map information for those without training in Geographic Information Systems (GIS). However maps are only as good as the underlying information they represent and for marine community groups in the UK an obvious problem with most freely available maps is that whilst mountain contours are clearly displayed, there is usually a lack of any bathymetric information indicating the depth of water bodies. Community groups that have the resources (time and expertise) may end up relying on a multipurpose GIS package (such as QGIS^18^, which is free and open source) for capturing spatial information about their data. However this software is complex and requires training to use successfully, and there is currently no single software solution for easily linking recorded GPS locations with species identified in camera footage.

In 2025 the authors started to develop Galathea, an application that supports coastal communities in taking rich datasets (such as video or photographs, and concurrently recorded GPS files) and annotating (coding) those data (in a method closely informed by Hiscock^19^, and compatible with Seasearch ‘Observer’ or ‘Surveyor’ methodologies). Once a survey has been coded the images are compressed and transferred to a server, accompanied by the coding information which is then restructured and mapped into an optimized database model enabling further analysis and reporting. The system makes it as easy as possible to capture the geolocation of a multitude of species and the underlying substrate, and store this alongside photographic evidence.

Galathea was built as a cloud-first application to minimize requirements on the user’s PC, and it is designed to scale smoothly as more community groups join the platform. It draws on modern development practices typically found in enterprise software, ensuring a fast, reliable and intuitive experience for the users. New functions are being added regularly, but the current functionality enables four main types of task: (1) Annotating and uploading videos/images with the substrata and organisms, linked with GPS data; (2) Viewing and exporting an individual uploaded survey (e.g. to see the location of each frame containing a specific species, or to complete a Seasearch form); (3) Analysing, reviewing and reporting locations of selected surveys (e.g. all BRUV drop locations or all locations containing a particular species or substrate); (4) Administrative tasks such as adding new users, new community groups, and new organisms are part of the user interface to enable rapid updates.

The core user functionality is annotation which has been made quite flexible in order to accommodate different survey methodologies (See Box 1). A requirement of many marine surveys is the classification of the underlying substratum since this is one essential component of identifying the underlying ‘biotype’ which in turn is required to ensure datasets are compatible with external databases such as Marine Recorder Online. The marine habitat classification system (JNCC^20^) is used with three possible levels depending on the ability of the user to specify this from the available information (Figure 2). Because this component is so important for future survey compatibility Galathea forces users to specify this, though for records where the substratum is not relevant (e.g. a surface survey identifying an otter) the ‘Unknown’ category can be used.

**Figure 2.**
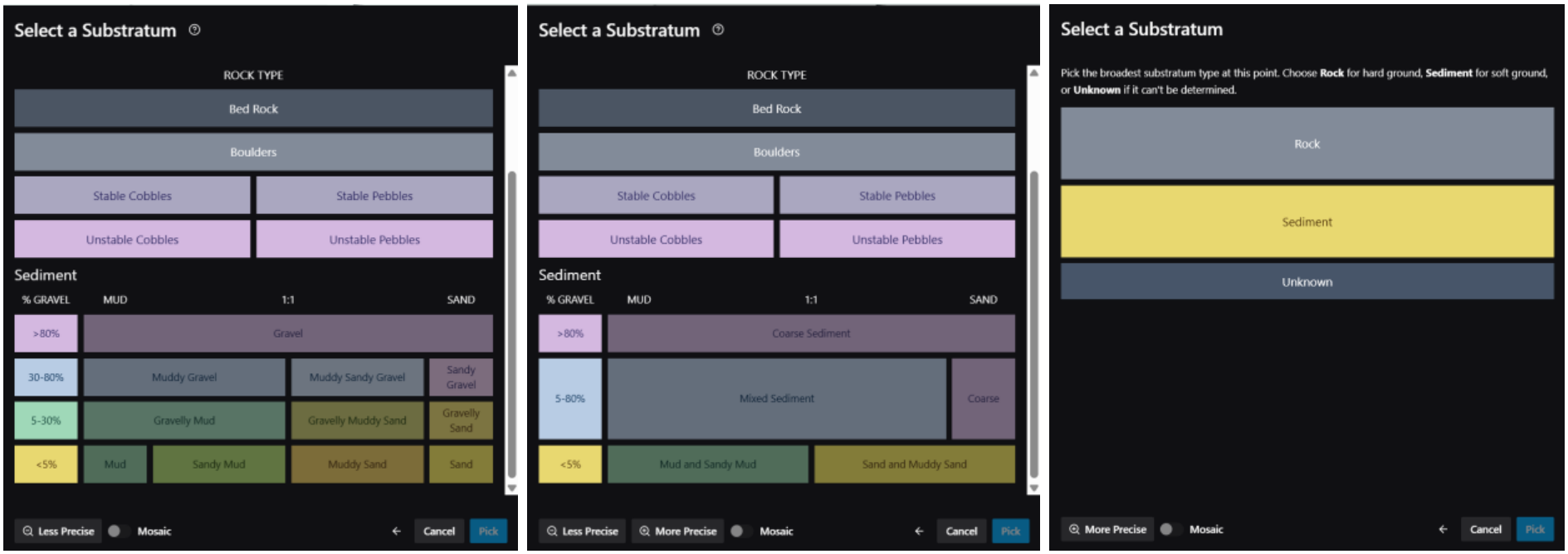
The first annotated image of each survey must be marked with the substratum, which can be chosen from one of three levels of precision: most precise (left panel) through intermediate precision (middle panel) to least precise (right panel). Organisms identified in all later images are ‘attached’ to that substratum throughout the survey. If there is a change in substratum because the camera moves (e.g. from sediment to bedrock) then the user marks this to ensure data accuracy. Where more than one type of substratum is present (e.g. boulders and gravel) this can be marked using a ‘mosaic’ of more than one substratum type.

Galathea has been designed to make the process of identifying organisms within an image as easy for a lay-person as possible, e.g. common names are the most visible label. Though there are inevitable weaknesses of this approach (i.e. multiple possible common names for the same species, or the same common names used for different species) each Galathea record also includes the scientific name and the AphiaID (a unique identifying number provided by the World Register of Marine Species, WoRMS^21^), which ensures that identified organisms will be compatible with external databases. This approach aims to bridge the needs of community surveyors with the existing recording systems. Whilst most organisms are identified to species level this is sometimes impossible without genetic testing or microscopic analysis. To avoid overclassification, organisms at Class, Family, Order and Phylum level can also be chosen where the individual species cannot be determined. This ensures that useful observations can be logged without encouraging volunteers to make identification beyond their expertise.

### Box 1. Annotating frames

Frames are annotated by using the dot or area tools, selecting the species (as outlined below) and then marking all the positions where that organism occurs in the current image. The process has been left purposely flexible in order to support a wide range of possible survey types. The current organism list contains ∼160 common species that have been observed during surveys across the west coast of Scotland, plus a complete list of all UK marine PMF species. The method of selecting a species from this list will vary depending on the desired speed: swift selection is appropriate when a very familiar species needs to be repeatedly selected to annotate numerous frames, whereas a slower approach will be needed when categorising a species for the first time to ensure accuracy. The main selection methods are listed here, starting with the most rapid: 1) Typing the first letters of the name filters the list so in just a few keypresses relevant species are shown for selection. (2) ‘Quick select’ shows a list of the most recent species selected, which is particularly useful when carrying out surveys where the same species keep alternating and need to be marked when present, e.g. switching between forest kelp and eelgrass, (3) The ‘Nearby’ function lists species that have been recorded in sites close to the current location (which starts to harness the power that comes from having a wider database of similar sites), (4) ‘Browsing’ lists of species filtered by common categories (e.g. bryozoans, cnidarians, crustaceans etc.). In addition to marking organisms, image frames can be marked as containing information (e.g. a photo of a dive watch or dive slate) or simply as an image for export (without annotation, mainly for flagging photos that would be suitable for sharing more widely).

Particular care has been taken to support the coding of PMFs. For example, BRUV surveys use a static camera, and pick-up mobile species that visit the baited camera: therefore the ‘NMax’ (most individual fish seen in a single image/frame) and the ‘time to first arrival’ are the main measures used to evaluate species such as spurdog sharks (*Squalus acanthias)*. For these types of survey users will want to mark the first frame showing the species of interest and also marking up the frame with the greatest NMax. There is a summary page that can be viewed during annotation to provide the current NMax of each species if this is needed (Figure 3). In contrast a snorkeller (towing a mobile surface-marker buoy with GPS unit) diving on an eelgrass meadow will likely be interested in measuring the extent of the site, and so coding may predominantly involve identifying frames that contain eelgrass. Galathea will then link this annotation with the GPS track to show the size of the region containing the static PMF species.

**Figure 3.**
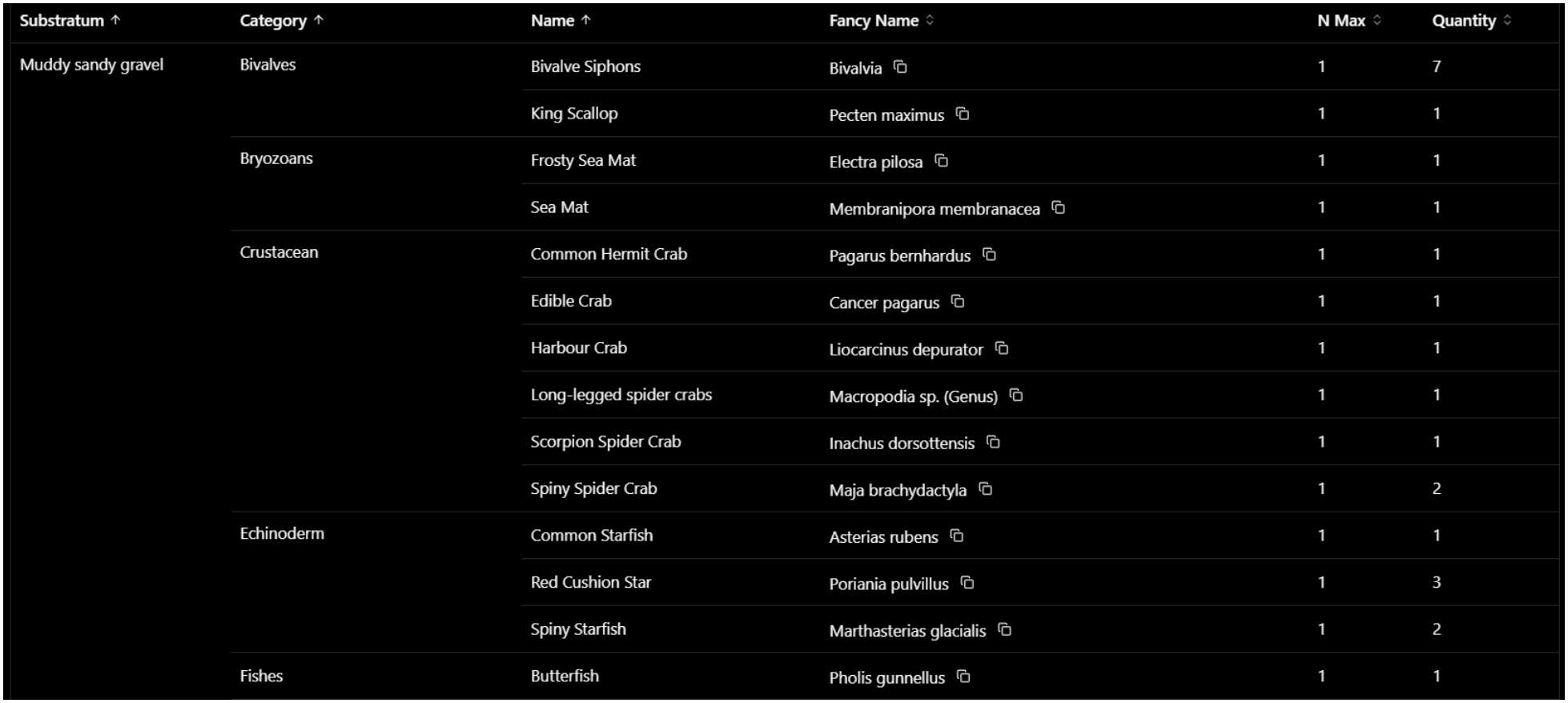
Example summary page during an individual survey showing the number of frames (‘Quantity’) each species has been marked within and the most marked in a single frame (‘N Max’). This page shows the substratum each species is attached to allow a check that coding has been performed correctly.

## RESULTS

After months of development Galathea first started being used for surveys in September 2025. The following section summarizes surveys that were input over 14 months up until November 2026.

### Summary of the number and type of surveys submitted

There were 52 surveys submitted on behalf of 5 organisations identifying 135 different species across 1241 stored image frames. A map of the areas with surveys (Figure 4) shows sites logged on the Isle of Lewis to the north and the Isle of Arran to the south, with the majority taking place in Argyll where MaCCOLL is based. MaCCOLL has made use of four different survey methods, the majority using a BRUV, whereas other areas have mainly used SCUBA methods (Table 1 provides a summary of surveys covering this period). An average survey took between 40-60 minutes to complete (with the most time-consuming component usually identifying unknown species). Consistent with BRUV surveys being the most common method, the most commonly logged substrate was ‘Mud’, and the most commonly annotated species was the long-clawed squat lobster (*Munida rugosa*, N = 207 frames found over N = 22 sites; incidentally early squat lobster abundance was the inspiration for the software name, and while ‘Galatheoidea’ would have been more accurate, it’s not so easy to spell as the squat-lobster Genus ‘Galathea’). The next most commonly observed species by site were langoustine (*Nephrops norvegicus*, N = 19), small-spotted catshark (*Scyliorhinus canicula*, N = 18) and whiting (*Merlangius merlangus*, N = 18).

**Figure 4.**
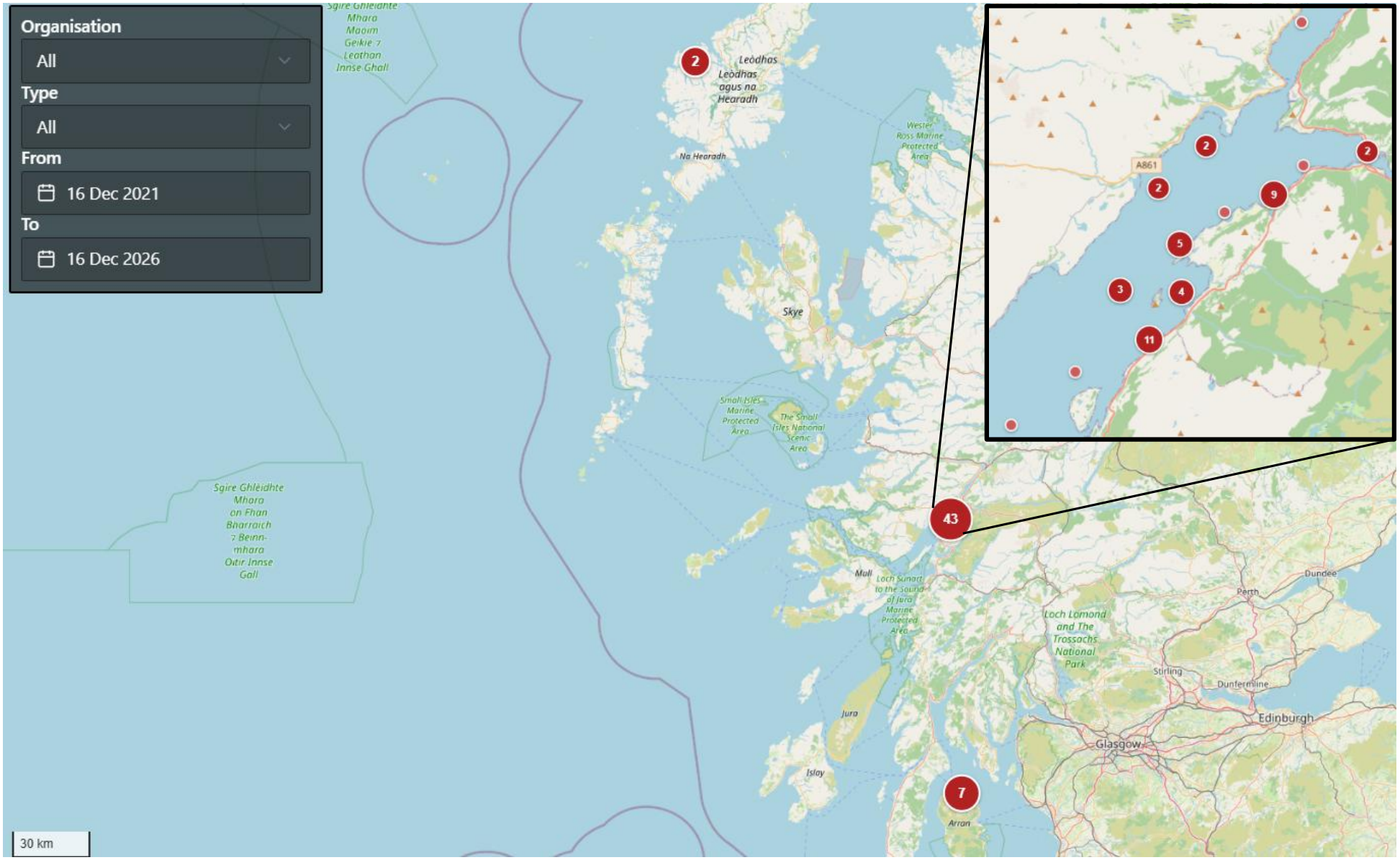
Map of the areas covered by surveys contained within Galathea in November 2026. The circles show the locations and numbers of surveys completed. In the software clicking or zooming in on the areas allows further interrogation of these sites, including finding and loading individual surveys.

In terms of PMF habitats surveys have been submitted for sites containing eelgrass, maerl, native oysters, and horse mussels, as well as a variety of species that can be indicative of PMFs e.g. tall sea pens in burrowed mud.

The next sections focus on two particular species to highlight the reporting capabilities of Galathea, firstly on a mobile species (spurdog sharks), and then contrasting this with a static habitat (seagrass).

### Species focus: spurdog sharks (Squalus acanthias)

Using the Organism Location function in the Reporting tool allows all locations where a species has been observed to be displayed. Searching for ‘spurdog shark’ flags nine sites of interest (Figure 5, Left panel, red circles, which the user can click on to see relevant frames from the individual survey). For these sites the largest Nmax was 4 individual spurdogs seen in a single frame (Figure 5, right panel). The average time to first arrival of spurdogs to the camera after reaching the seabed was 27 minutes (indicating a travel distance of ∼180m, based on various assumptions including an immediate response to the BRUV odor plume, a straight line path, a swim speed of 1.78 m/s and a water current speed of 0.12 m/s), though some sightings occur within 1 minute indicating the sharks were already at the site when the BRUV was dropped. All nine sites were at a depth of 40m or deeper and further than 180m apart.

**Figure 5.**
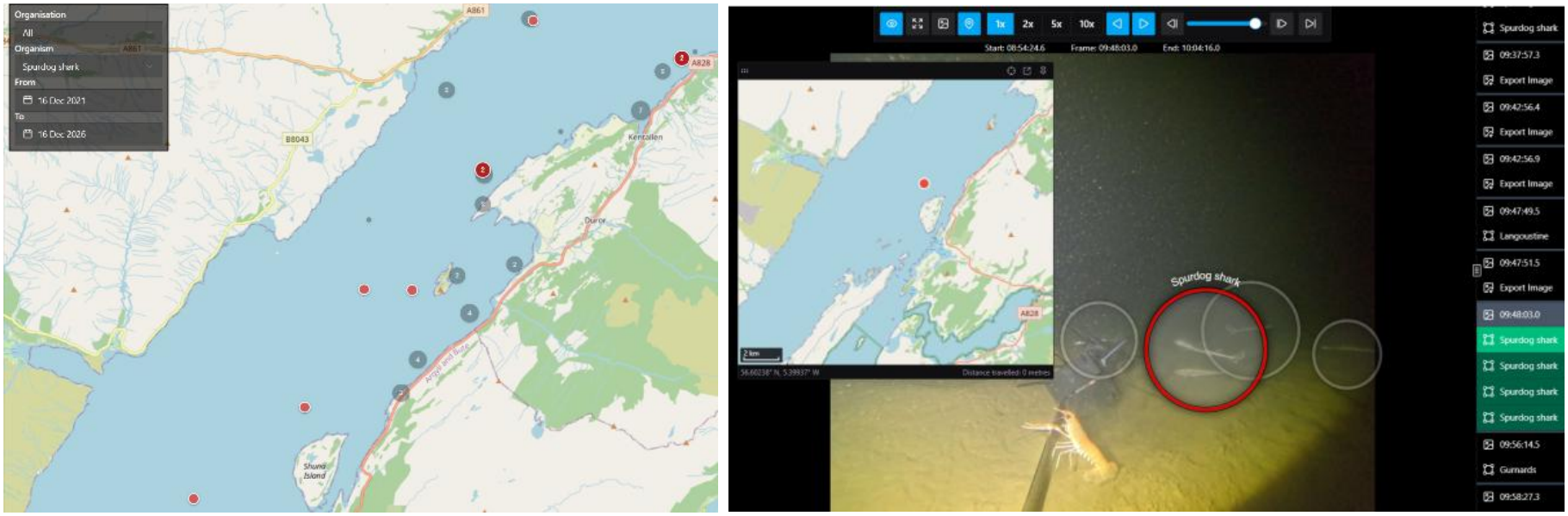
Left panel: Searching for single species shows geographic spread. Sites containing the species are shown with red circles, whereas grey circles show sites without. Right panel: Clicking on a site in Galathea reveals the evidence for that species recorded at that site, in this case N=4 spurdog sharks.

### Habitat focus: Eelgrass (Zostera spp.)

When images and GPS have been recorded together, the functionality of Galathea enables the user to display all the locations within a single survey that contains a single species. This is particularly useful for establishing the extent of PMF habitats such as eelgrass (Figure 6). Galathea currently contains 53 recorded locations across two survey sites that contain eelgrass.

**Figure 6.**
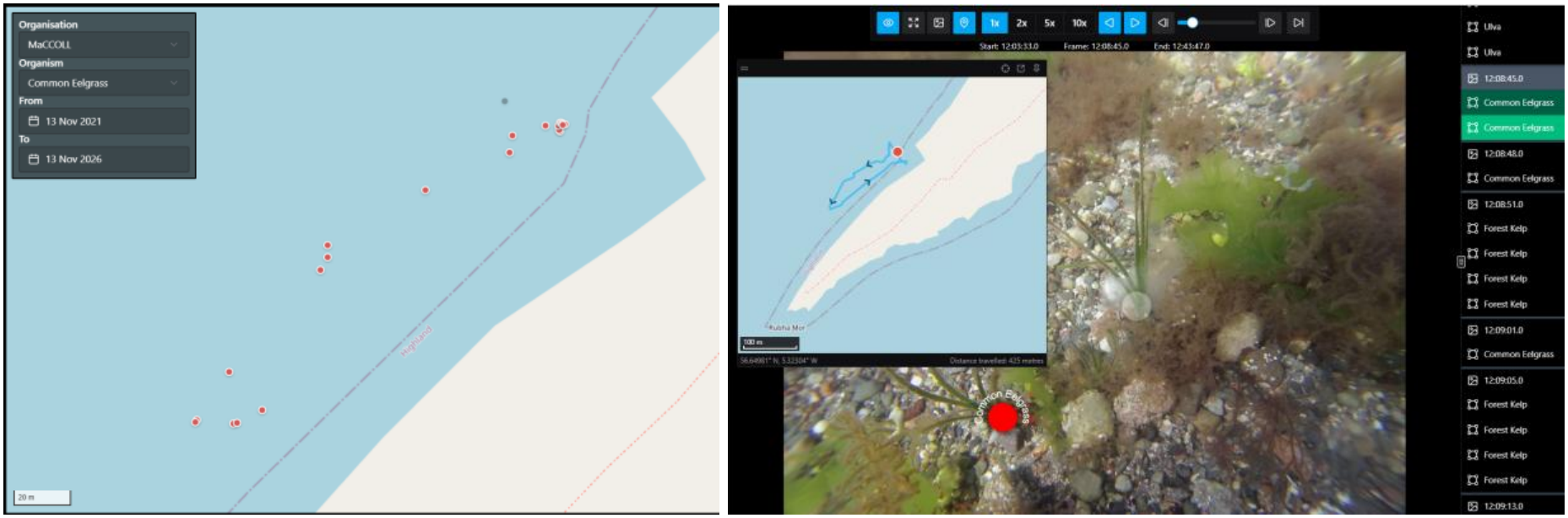
Left panel: Galathea reports all the locations for eelgrass when searched for across all records. If clicked on, these points take the user to the specific image underpinning the data in that location. Red dots indicate species records, grey dots indicate records with species absent.

## DISCUSSION

Existing marine data recording systems are of limited use by community groups because they do not aid in rapid communication with stakeholders about activities, or enable future activities to be planned. Galathea solves both these problems:

1. Activity reports can be generated that are filtered by date range, activity type and species/habitat are ideal for providing information for funders, reporting back about activity to trustees and group members, and to inform potential restoration aims (e.g. over time the same sites can be resurveyed to look for deterioration or improvements). MaCCOLL is currently funded by the Highlands & Islands Environment Foundation (HIEF)^22^, and having all data stored in Galathea has made it much easier to report back on various reporting metrics including the number of species monitored. The MaCCOLL biodiversity baseline project coordinator could also use Galathea to quickly retrieve images of spurdog sharks for sharing with the community group in one of the regular newsletters. Galathea reports will be very useful for submitting a response to the current government consultation over MPA/PMF areas, given that current proposals would mean the MaCCOLL region would not receive any protection despite there being a number of PMFs present.
2. Surveys can be viewed and shared with other users, enabling community groups to plan future surveys based on all surveys available to them in the system. For example, visualisation of existing Galathea datasets suggests that future surveys looking for spurdogs should target sites of depth 40m or deeper. This information will enable more powerful predictive tools to be developed when combined with new functions (currently in development) that display bathymetry (Figure 7).

**Figure 7.**
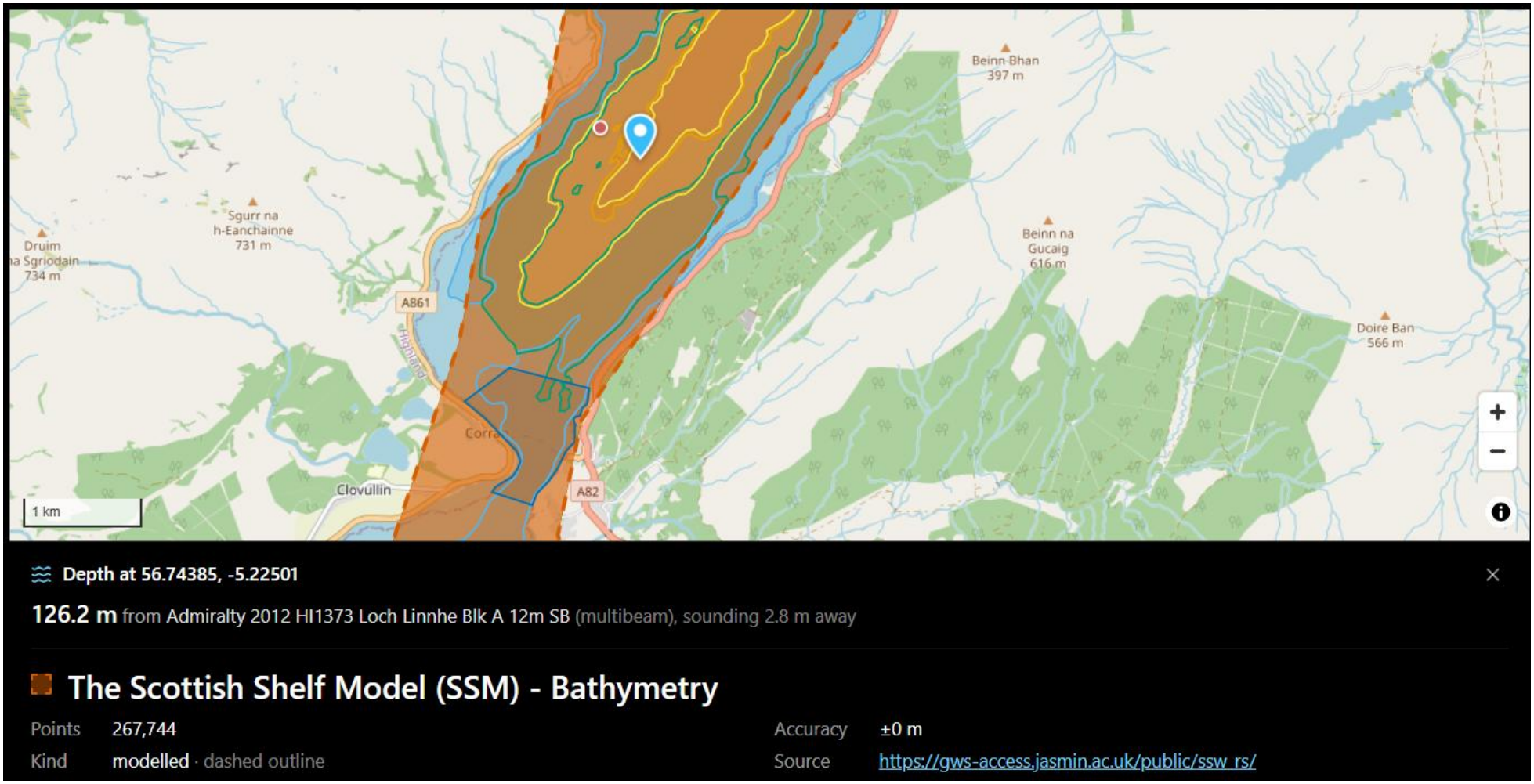
In order to determine the biotypes accurate site characteristics such as depth are needed. These data could also be used to build predictive models for species/habitats to aid the planning of future site surveys.

These examples demonstrate how Galathea has facilitated use of the same datasets in multiple different ways (enabling scientific recording, community engagement and organisational accountability), adding value to the survey effort and making the most of the resulting data for the community group.

There are other benefits of Galathea such as the prevention of data loss using cloud computing to provide a reliable backup for community groups. Indeed, utility is so great that there have been discussions over whether other local projects without large image/video datasets (e.g. beach litter projects or water quality testing) might also benefit from the using Galathea. The two ‘surface’ surveys included in Galathea (Table 1) are very recent tests of this wider functionality, that go beyond the initially planned survey methodologies, but demonstrate it is possible to successfully log a very small number of photos of a single species: an otter (*Lutra lutra*) hunting in the sea (photographer on shore), and a harbour porpoise (photographer in a kayak). Capturing a wider set of variables in this way could potentially answer some really interesting questions about how diverse sets of measures interact.

It is worth emphasizing here that the importance of community-led environmental monitoring goes beyond simply increasing the overall quality and numbers of biodiversity records. The collation of records at a local level builds institutional memory within the CCG (supported by strong evidence) and allows groups to share knowledge about their local environment fostering community stewardship. By facilitating groups to interrogate, communicate and use their own observations Galathea can strengthen community agency in environmental conservation.

### Limitations

Galathea has been developed rapidly, and is still in the relatively early stages, with use predominantly by a single community group (MaCCOLL). It was first presented to other groups in April 2026 at the sixth CCN Gathering with significant interest by a number of the groups present. Further online demonstrations have been given to other groups, so we hope to see more widespread use over the coming year. We anticipate that wider use will lead to important feedback that will further improve Galathea to meet other unanticipated needs of CCGs.

Galathea continues to be developed by community volunteers with no external financial support. There are many additional functions that are planned when time allows. Adding new species is currently a manual administration task limited to approved users in order to avoid duplication or errors being introduced. In the future we plan to enable all users to search external databases (such as WoRMS) to add new species to Galathea. Selecting organisms currently relies upon the user recognizing the written name (e.g. after consulting a reference book), but we plan for Galathea to present example images of species to aid identification. As the number of records increases, the library of tagged images in Galathea will itself become a powerful training tool for novice observers, showing images of species near the current survey location. Storing and sharing the expertise of volunteers identifying species in this way is a very efficient use of volunteer time.

Galathea currently supports the identification of species that form PMFs (along with the underlying substrate), but in order for species like eelgrass to qualify as a PMF, each bed needs to be of sufficient size and density (at least 25m^2^ and 5% density^23^). Currently Galathea doesn’t have functionality to accurately measure density, but we plan to add the ability to calibrate images that contain a quadrat of specified size in order to calculate whether PMF thresholds have been met.

A key benefit of a system like Galathea is making it easier for community groups to record and analyze their own data, however, the issue of data quality and trust will always be a potential issue. There is a tension between having high-quality data in small amounts versus larger amounts of potentially lower quality data. We would argue that the paucity of data for much of the British coastline suggests that stringency has tended to be at the detriment of data volume. Most databases are controlled by experts who are required to perform checks on submitted data. Some checks are beneficial for finding simple data entry errors but hardly requires great expertise (e.g. incorrect time/date/location entered) - a good user interface combined with smart software cross-referencing (e.g. comparing user inputted details against photo/video metadata and GPS records) can reduce these sorts of errors and free up time to be spent on checks that do require expertise, e.g. identification or misidentification of organisms and substrata. Experts can spot errors in data where there is an inconsistency between organisms and the recorded substrata (e.g. forest kelp does not grow in sand and seagrass doesn’t grow on bedrock), but also where a species level identification has been made where that level of specificity is not really possible based on the data available. For example, there are a number of species (e.g. maerl) that would require genetic testing in order to identify to species level, so species cannot be recorded with accuracy. For other species it may come down to the quality of the photos that were taken to see whether a particular diagnostic feature is visible. We hope that future iterations of Galathea will have built-in functionality for surveys to be checked and corrected by experts (with feedback given to volunteers) to improve data quality and to continue to train community groups.

Whilst it is unclear what level of data accuracy should be tolerated in this domain given the costs associated with extremely stringent requirements (e.g. when comparing 95% vs. 99% accuracy, Lawson et al.^24^) one of the benefits of Galathea is that it provides a platform that could provide data with different levels of validation/verification, at different stages, depending on the demands of the viewer. Currently all data is available immediately after submission for community group use. Whilst this could be effectively considered ‘unverified’, it is supported by image evidence, and for the purposes of most community group activity this is more than sufficient. Future functionality could label such data as ‘Lower confidence’ but then queue these surveys to be checked by other surveyors: i) within a community group, ii) across community groups, and/or iii) by external independent experts. Depending on the expertise of those performing checks, surveys could be given an appropriate quality rating. Checks taking place within Galathea will also help to develop rules that can inform future surveys. Whilst Galathea users can already flag ‘unknown’ species, functionality is planned that will ensure these images can be shared amongst the wider marine science community to help to collectively identify organisms. Every validated record in Galathea adds to a powerful potential training dataset for novice users to learn what species look like in their region, to help increase the number of trained community volunteers.

There are a number of further developments planned for Galathea to continue to improve functionality. Currently our priority is to explore how best to upload data from Galathea so it will appear in recognised databases (e.g. Marine Recorder Online^12^ and the NBN Atlas^25^). One of the main challenges here is ensuring that the biotope of each site can be accurately identified (Connor et al.^26^). Biotopes are classified based on the community of species and the habitat, so the species and substratum already captured in Galathea are crucial for this identification, but habitats are also defined based on factors such as the depth, salinity, wave exposure and tidal stream strength at that site. Whilst there are some freely available digital sources of information that can be accessed to extract relevant information, these are limited in various ways (partially due to the complexity of sea loch locations, where accurate extrapolation of data is not trivial). For example the Scottish shelf model^27^ provides a comprehensive source of UK data, however the root source of data for each location isn’t specified (e.g. Satellite vs. LiDAR). The main concern here relates back to the issue of providing a transparent confidence estimate of the accuracy of data. Calculating this information with known reliability for any point is a challenge, but work is already underway to provide this functionality within Galathea (Figure 7). Once completed this will improve on most existing biotope approaches since it will provide a transparent suggested biotope for every GPS location in a survey track (not just at a single site level).

The final challenge that will become more pressing as the number of Galathea users increases, is the problem of running costs. Currently the software and data are hosted by Microsoft Azure, relying upon non-profit credits that are requested annually. Some processes are more expensive than others (for example accessing files that were previously in ‘cold’ storage), but certainly as other community groups use Galathea running costs will increase and at some point they will exceed the annual credits. The cost per use model limits the extent to which Galathea can be made publicly available (e.g. automated ‘bot’ attacks would rapidly drain the budget). To manage this issue we are currently only planning to support to UK CCGs but we are investigating potential sources of funding to manage this issue to ensure we can meet future demand. Groups can register their interest at https://www.galathea.app/.

## RESOURCE AVAILABILITY

### Lead contact

Requests for further information and resources should be directed to and will be fulfilled by the lead contact, Richard Wilkie.

### Materials availability

This study did not generate new unique reagents.

### Data and code availability

- All data reported in this paper will be shared by the lead contact upon request.
- Whilst this paper does report original code, the real innovation lies in the application context rather than in any underlying algorithms.
- Any additional information required to reanalyze the data reported in this paper is available from the lead contact upon request.

## ACKNOWLEDGMENTS

Thanks to Dr Clare Harley, Campbell Thompson (Trustee of MaCCOLL), Owen Paisley (West coast coordinator for Seasearch Scotland), and Ed Thompson (Marine Citizen Science Coordinator, NatureScot) for providing feedback on Galathea and this manuscript. Thanks to all CCN groups that have started using Galathea and provided feedback. Thanks to funders of MaCCOLL, in particular Fauna & Flora for supporting MaCCOLL activities and CCN meetings, NatureScot for funding BRUV equipment, and HEIF for funding the V.L. at MaCCOLL. Thanks also to Microsoft for the Non-Profit Azure credits and What3Words for providing Galathea free access to their API.

## AUTHOR CONTRIBUTIONS

Conceptualization, R.M.W. and J.D.; methodology, R.M.W. and J.D.; investigation, R.M.W. and J.D.; data analysis and interpretation, R.M.W., J.D. and V.L.; writing – original draft, R.M.W..; writing – review & editing, R.M.W., J.D. and V.L.

## DECLARATION OF GENERATIVE AI AND AI-ASSISTED TECHNOLOGIES IN THE WRITING PROCESS

During the preparation of this work, the author(s) used Claude (Anthropic) to check the references against their sources and format them according to iScience style. After using this tool, the author(s) reviewed and edited the content as needed and take(s) full responsibility for the content of the publication.

## REFERENCES

1. Marine and Coastal Conservation of Loch Linnhe (MaCCOLL). https://www.maccoll.org.uk/.

2. Scottish Charity Regulator (OSCR). Charity Details: MaCCOLL (SC053088). https://www.oscr.org.uk/about-charities/search-the-register/charity-details?number=SC053088.

3. Coastal Community Network, Scotland. https://www.communitiesforseas.scot/.

4. Adams, D. (2026). Argyll Coast and Islands Hope Spot extends waters. ArgyllBute24, 5 October 2026. https://argyllbute24.co.uk/argyll-coast-and-islands-hope-spot-extends-waters/.

5. Important Shark and Ray Areas (ISRA). Firth of Lorn ISRA. https://sharkrayareas.org/portfolio-item/firth-of-lorn-isra/.

6. Preston, J., Debney, A., Gamble, C., Hardy, M. J., Underwood, G. J. C., Garbutt, A., Harley, J., Baker, R., Dunk, R. M., Grigg, M., et al. (2025). Seascape connectivity: evidence, knowledge gaps and implications for temperate coastal ecosystem restoration practice and policy. npj Ocean Sustain. 4, 33. 10.1038/s44183-025-00128-3.

7. Scotland’s Aquaculture. Fish Escapes Data. https://aquaculture.scotland.gov.uk/Data/FishEscapes.

8. Marine Conservation Society. Seasearch. https://www.mcsuk.org/what-you-can-do/volunteering/seasearch/.

9. Scottish Seagrass Collaborative. https://www.scottishseagrasscollaborative.com/.

10. Project Seagrass. https://www.projectseagrass.org.

11. Project Seagrass. SeagrassSpotter. https://www.projectseagrass.org/seagrassspotter/.

12. Marine Recorder Online. https://www.marine-recorder.org.uk/.

13. Geodatabase of Marine features adjacent to Scotland (GeMS). https://opendata.nature.scot/maps/0e722e3e911e424f8dacac5a587c0dfb/about.

14. NatureScot. Community-led Marine Training. https://www.nature.scot/funding-and-projects/community-led-marine-biodiversity-monitoring-project/community-led-marine-training.

15. GBIF. Seasearch records in Scotland between 1977 and 2021. https://www.gbif.org/dataset/990e845f-836b-4467-bc5f-46c8495259ec.

16. Wildlife Insights. https://www.wildlifeinsights.org/.

17. WildEye. TrapTagger. https://wildeyeconservation.org/traptagger/.

18. QGIS Geographic Information System. QGIS Association. https://qgis.org/.

19. Hiscock, K., ed. (1996). Marine Nature Conservation Review: Rationale and Methods (Joint Nature Conservation Committee).

20. JNCC (2022). The Marine Habitat Classification for Britain and Ireland Version 22.04. https://mhc.jncc.gov.uk/.

21. World Register of Marine Species (WoRMS). https://www.marinespecies.org/.

22. Highlands & Islands Environment Foundation (HIEF). https://hief.scot/.

23. NatureScot. Priority Marine Feature: Seagrass beds (subtidal only). https://www.nature.scot/doc/priority-marine-feature-seagrass-beds-subtidal-only.

24. Lawson, C.L., Chartrand, K.M., Roelfsema, C.M., Kolluru, A., and Mumby, P.J. (2025). Broadscale reconnaissance of coral reefs from citizen science and deep learning. Environ. Monit. Assess. 197, 814. 10.1007/s10661-025-14261-6.

25. NBN Atlas. https://nbnatlas.org/.

26. Connor, D.W., Dalkin, M.J., Hill, T.O., Holt, R.H.F., and Sanderson, W.G. (1997). Marine Nature Conservation Review: marine biotope classification for Britain and Ireland. Volume 2. Sublittoral biotopes. Version 97.06. JNCC Report, No. 230.

27. Marine Scotland. Scottish Shelf Model. https://marine.gov.scot/?q=themes/scottish-shelf-model.

